# Spatial spread of influenza A virus within the lung is not restricted by type I or type III interferon signaling

**DOI:** 10.64898/2026.12.16.774651

**Authors:** EF Rowland, Z Davis, J Rivera-Cardona, G Shipman, N Kakuturu, C Kieffer, CB Brooke

## Abstract

The progression of influenza A virus (IAV) infection is thought to be determined in part by the ability of the type I and type III interferon (IFN) signaling pathways to restrict viral spread by limiting the availability of susceptible cells. To evaluate the relative contributions of type I and type III IFN signaling in controlling the spatial spread of IAV, we quantified the 3D spatial dynamics of both viral spread and the IFN response in the mouse lung. Loss of either type I or type III IFN receptor alone did not impair interferon stimulated gene (ISG) induction, whereas loss of both receptors significantly reduced the magnitude and the spatial spread of ISG expression. Surprisingly, the combined loss of both type I and type III IFN receptors had no appreciable effect on the spatial spread of virus during the first four days of infection, suggesting that IFN plays a limited role in restricting the early spatial spread of IAV.

**SUMMARY:** The 3D spatial dynamics of virus and innate immune signaling within complex tissues are poorly understood. We visualized the spread of influenza virus and interferon signal within the mouse lung. Interferon signaling had no appreciable effect on viral spatial spread.

## INTRODUCTION

Influenza virus populations are highly spatially structured within the host during infection^1–6^. The discrete patterns of viral spatial spread over the course of infection have implications for pathogenicity, within-host viral evolution, and forward transmission potential^7–10^. Viral spatial dynamics are likely shaped by a combination of structural and biochemical impediments to virion diffusion (e.g. mucociliary clearance), viral features such as superinfection exclusion^6,11^, and the actions of the innate and adaptive immune response to infection. Defining the relative contributions of these factors in influencing the dynamic spatial dimensions of viral populations over the course of infection is key for better understanding viral evolution and pathogenesis.

The interferon (IFN) system can play an important role in restricting viral dissemination^12^. Detection of pathogen-associated molecular features triggers the synthesis and release of soluble type I and type III IFNs, depending on the cell type, which can diffuse and trigger the expression of hundreds of interferon stimulated genes (ISGs) in neighboring cells, rendering them resistant to infection^13,14^. While both type I and type III IFN can contribute to anti-viral immunity, the receptor for type I IFN is ubiquitous while the type III IFN receptor is largely restricted to specialized epithelial and immune cell types^12^. Based on these distinct expression patterns and differences in expression kinetics, type I and type III IFNs have been suggested to play distinct roles in controlling IAV infection^15^.

Recent advances in tissue clearing, light sheet microscopy, and probing techniques enable quantitative, high-resolution three-dimensional (3D) visualization of protein and nucleic acid localization in whole, intact tissues^16–21^. These methods collectively have the potential to reveal the 3D dynamics of both viral replication and host immune activation across the complex architecture of entire organ systems. Here, we developed and applied a tissue clearing and staining workflow to define the relative contributions of type I and type III IFN in restricting the spatial spread of IAV in the mouse lung. We find that type I and type III IFN signaling play functionally redundant roles in driving the ISG response to IAV infection in the lung, but that this response has a negligible effect on viral spatial spread.

## RESULTS AND DISCUSSION

### Type I and Type III interferon signaling are redundant during the early stages of IAV infection

Type I and type III IFNs exhibit different induction kinetics following IAV infection in the mouse model^15,22^, suggesting that they might play distinct roles in the early control of viral spread. To disentangle the relative contributions of type I and type III IFN signaling to early patterns of viral spread and ISG induction, we infected wild type mice (WT; C57BL/6J) mice, *Ifnar1^-/-^* mice (lacking the type I IFN receptor), *Ifnlr1^-/-^* mice (lacking the type III IFN receptor), and *Ifnar1^-/-^ Ifnlr^-/-^* mice (DKO; lacking receptors for both type I and type III IFN) with 200 TCID_50_ of the mouse-adapted IAV strain A/Puerto Rico/8/1934 H1N1 (PR8) via the intranasal route (**Fig 1**).

We evaluated the effects of type I and type III IFN signaling on viral replication by quantifying fully infectious particles (by TCID_50_) and viral RNA load (by RTqPCR measurement of M-segment copy numbers) in the mouse lung (**Fig 1 A-B)**. We failed to detect a significant difference in viral titers between WT mice and either *Ifnar1^-/-^* or *Ifnlr1^-/-^* mice at any of the timepoints tested. Viral genome copies were also comparable across genotypes, with one exception at 2 dpi where they were modestly but significantly higher in DKO mice than in *Ifnlr1^-/-^* mice (**Fig 1B**). Overall, loss of type I IFN signaling, type III IFN signaling, or both had little effect on viral titers over the first 4 days of infection in this system.

We next compared the induction of IFN and ISG transcription over the first 4 days of infection between mouse genotypes (**Fig 1 C-G)**. We detected no significant differences in *Ifnl3* induction across genotypes (**Fig 1C**). At 2 dpi, *Ifn-β* transcript was significantly higher in *Ifnlr1^-/-^* and DKO mice than in WT mice; however, no group exhibited significantly higher *Ifn-β* levels compared with mock-infected controls (**Fig 1D**). No significant differences in IFN induction were observed at 3 or 4 dpi. As expected, induction of the ISGs *Ifit3*, *Isg15*, and *Mx1* was significantly reduced in DKO mice compared to the WT and the single knockouts (**Fig 1 E-G**). ISG induction did not differ significantly between WT and *Ifnlr1^-/-^* mice at all timepoints tested, suggesting that type III IFN signaling was largely dispensable for ISG induction in this system. ISG induction in *Ifnar1^-/-^* mice was still robust compared with that observed in DKO mice, suggesting that type III IFN signaling could largely compensate for the absence of type I IFN signaling during the first 4 dpi (**Fig 1 E-G**). Altogether, these data suggest that type I and type III IFN signaling are largely redundant in driving ISG responses in the lung during the first 4 days of infection.

**Figure 1.**
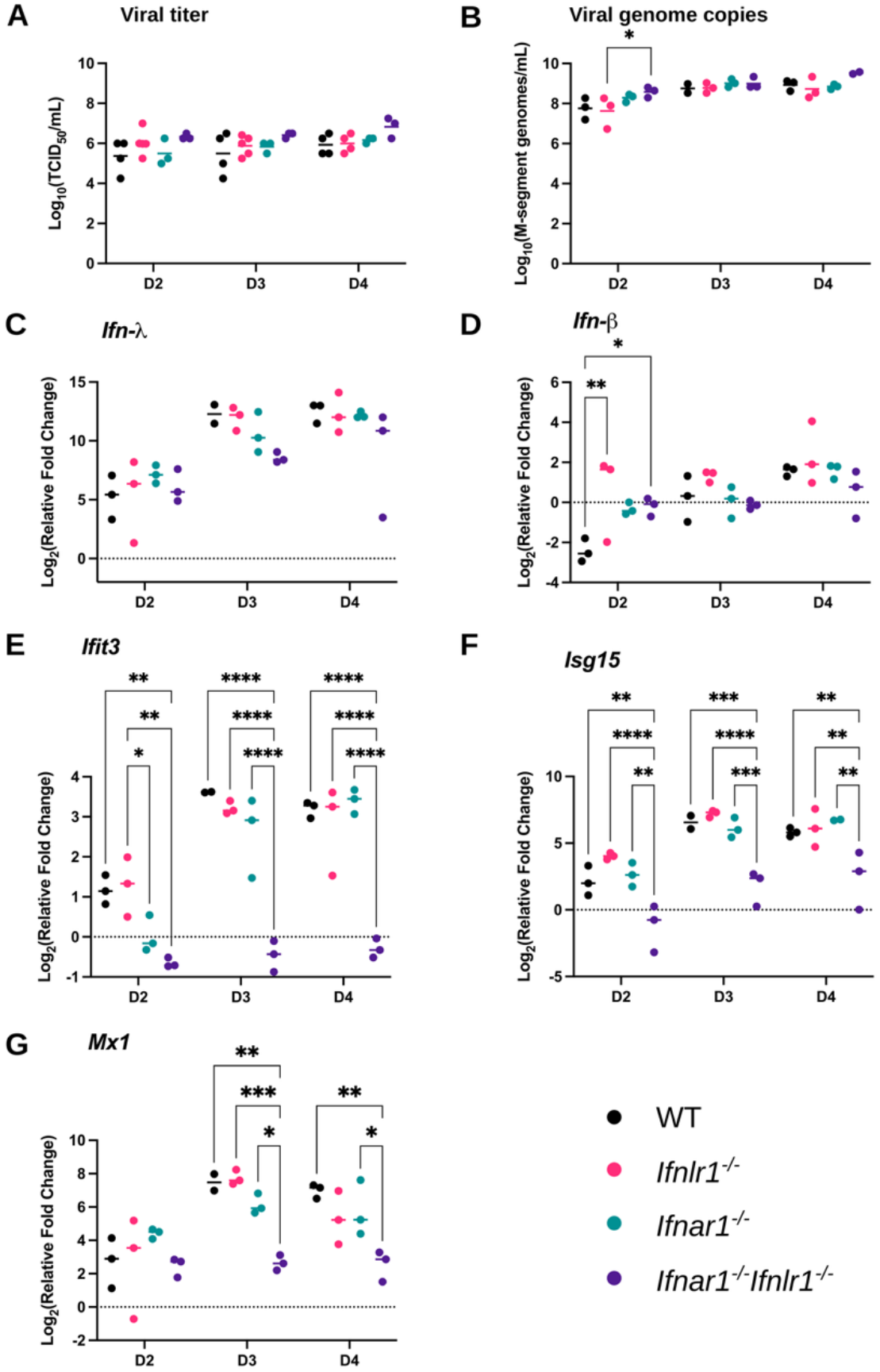
Loss of both type I and type III IFN signaling is required to significantly impair antiviral gene induction. C57BL/6J mice (WT, black), Ifnlr1^-/-^ (red), Ifnar1^-/-^ (teal) and Ifnar1^-/-^ Ifnlr1^-/-^ (DKO, purple) were infected intranasally with 200 TCID_50_ PR8, left lungs were collected at 2-, 3-, 4-days post infection (n = 2-4 per group, per day). We measured viral infectious titers (**A**) and viral genome copy number (**B**) by TCID50 assay and qPCR of the M-segment. Fold-change induction of Ifn-λ3 (**C**), Ifn-β (**D**), Ifit3 (**E**), Isg15 (**F**), and Mx1 (**G**) transcripts relative to genotype-matched mock-infected controls was measured by qPCR. Fold-change data were log₂-transformed and viral titers and genome copies were log₁₀-transformed prior to analysis. Genotypes were compared within each day post infection by two-way ANOVA (genotype × day, with interaction term) followed by Tukey’s multiple comparisons test. Only statistically significant comparisons are shown. *P<0.05, **P<0.01, ***P<0.001, ****P<0.0001.

### 3D imaging of host and viral gene expression within intact mouse lungs

While we failed to observe significant differences in bulk viral titers between WT, *Ifnar1^-/-^*, and *Ifnlr1^-/-^* mice, it remained possible that this relatively crude metric may obscure biologically important differences in how type I and type III IFN signaling act to restrict viral spatial spread within the lung. To address this possibility, we developed an imaging workflow to visualize the spatial dynamics of viral spread and ISG induction across the intact lung in 3 dimensions. In brief, we stained host and/or viral transcripts using a sequential fluorescence *in situ* hybridization (FISH) based staining method, hybridization chain-reaction (HCR)^23^, followed by immunostaining, iDISCO+ based tissue clearing with dibenzyl ether, and fluorescent imaging on a light sheet fluorescent microscope (LSFM)^23–25^ (**Fig 2A**). To validate the method, we infected WT mice with 200 TCID_50_ of PR8 via the I.N. route and then harvested and imaged lungs at 3 days dpi.

We visualized intact tissue architecture by capturing both wheat germ agglutinin (WGA) staining of cell membranes and autofluorescence in the 488 nm channel (**Fig 2 B,C)**. We then visualized the spatial distribution of viral replication by immunofluorescence targeting the viral NP protein and IFN signaling by HCR staining of the ISG, *Ifit3* (**Fig 2 B,C)**. We used two spatial metrics to quantify protein and RNA fluorescence signal in the lung: expression volume and signal intensity. For both NP and *Ifit3*, we generated a space-filling mask to depict total expression volume. We segmented fluorescence intensity into 10 μm spheres and color-coded each sphere by mean fluorescence intensity (MFI) to illustrate local differences in relative levels of NP and *Ifit3* expression throughout the lung (**Fig. 2B,C**). We observed viral signal both as branching, tubular structures and as rounded foci distributed through the lobe consistent with conducting airways and alveoli structures of the lung, respectively. In contrast, *Ifit3* signal appeared almost entirely within branching, tubular structures implying *Ifit3* signal is largely restricted to the conducting airways.

**Figure 2.**
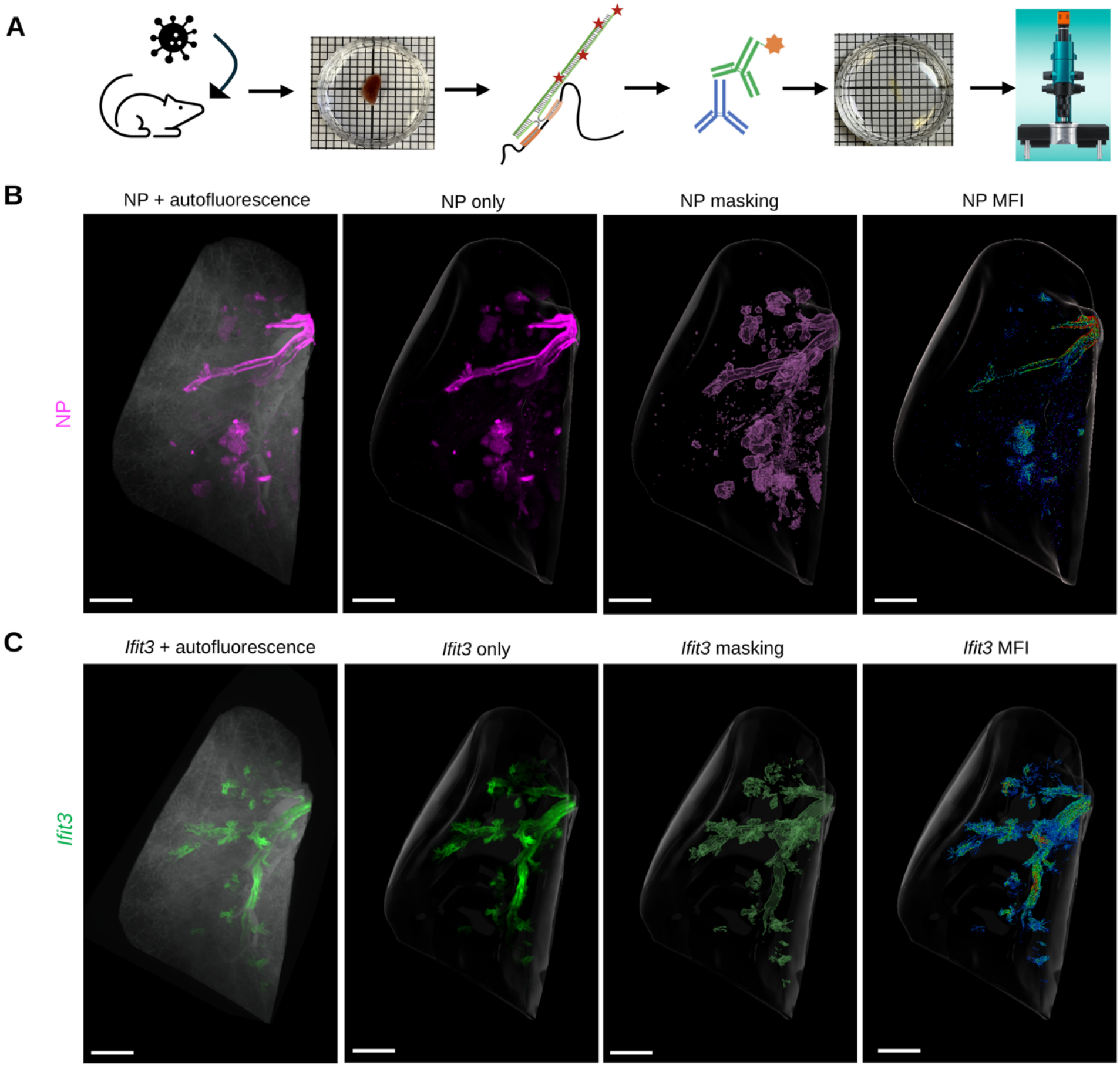
Tissue fluorescent staining and clearing workflow reveals localization of viral infection and host Ifit3 response. Left lung lobes were collected from C57BL/6J female mice intranasally infected with 200 TCID_50_ PR8 at 3 days post infection, fixed, and immunofluorescently stained for Ifit3 host transcript and PR8 NP protein, followed by tissue clearing (iDISCO+) and light-sheet fluorescence imaging. (**A**) Schematic of experimental workflow. (**B**, **C**) Representative lobes imaged for NP (magenta, **B**) and Ifit3 (green, **C**). For each target, panels show (left to right): target fluorescence overlaid on tissue autofluorescence (gray), target fluorescence alone with a trace of the lobe outline, target volumetric surface mask used to quantify volume (µm^3^), and the mean fluorescent intensity (MFI) of the raw fluorescence segmented into 10 µm spheres was color coded from lowest (blue, 1163) to highest MFI (red, 10^4^) within the volumetric trace for each target. Visualization and quantification was performed in Imaris and further described in the materials and methods section. Scale bars are 1mm.

### 3D spatial relationships between virus and ISG expression during infection

To capture how the spatial relationships between viral replication and the host IFN response change over the course of infection, we infected mice as described above and collected lungs at 1, 2, and 3 dpi (**Fig 3A-C**). We visualized viral NP and host *Ifit3* expression during infection and quantified signal volume and intensity as described in the previous section (**Figure 3D-E**). At 1 dpi, viral signal was observed at small foci dispersed throughout the lung, while *Ifit3* signal was not detectable above background (**Fig 3A**). This is consistent with prior reports of a 1-2 day delay in the induction of innate immune responses to IAV infection in the mouse lung^26^. By 2 dpi, NP+ foci in the alveolar spaces increased in size and viral signal was also detected in larger branching patches likely corresponding to conducting airways (**Fig 3B**). *Ifit3* signal was also readily observed by 2 dpi, though it appeared to be restricted to the conducting airways (**Fig 3B**). These patterns were maintained at 3 dpi (**Fig 3C**), and the signal volume and intensity of both NP and *Ifit3* were largely unchanged from 2 to 3 dpi (**Fig 3D,E**).

Across all the tissues examined, we observed little spatial overlap between NP and *Ifit3* signals (**Fig 3A-C**). To more rigorously quantify the extent of co-localization of virus and *Ifit3* signals at different time points, we calculated the percentage of either NP or *Ifit3* volume that overlapped in each sample (**Fig 3F**). While the overlapping fluorescent signal remained relatively low for both targets at all time points examined (always <30% of the total expression volume), the percentages of overlapping NP and *Ifit3* signal volumes diverged between 2 and 3 dpi. The percentage of *Ifit3*+ volume that overlapped with NP steadily increased from ∼3% to ∼20% from 1 dpi to 3 dpi. In contrast, the percentage of NP volume that overlapped with *Ifit3* volume peaked at ∼26% at 2 dpi then decreased to <10% by 3dpi. These data were consistent with a model where ISG induction is highly effective at preventing viral replication.

**Figure 3.**
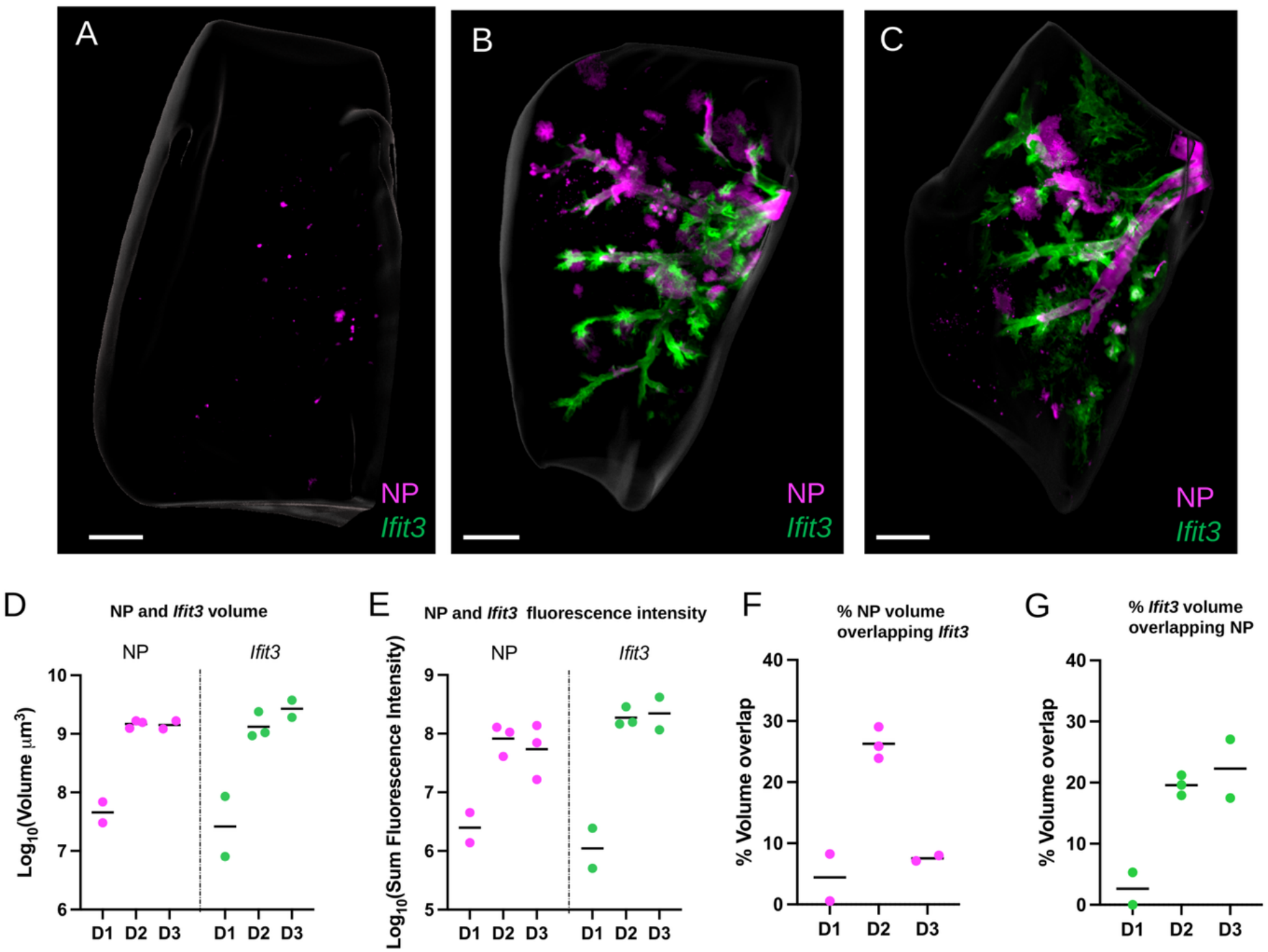
Viral spread and Ifit3 induction expand and increasingly co-localize over the course of infection. We collected 200 TCID_50_ PR8-infected left lung lobes and stained for both NP and Ifit3 at one-, two-, and three-days post infection (n = 2-3). Representative lobes with NP (magenta) and Ifit3 (green) at 1-(**A**), 2-(**B**), and 3-(**C**) days post infection are shown, with tissue volume outlined in gray. Total fluorescence volume (**D**) and summed fluorescence intensity (**E**) were quantified for NP and Ifit3 at each timepoint (Fig 2). The percentage of total NP volume overlapped with Ifit3 signal (**F**) and the percentage of total Ifit3 volume that overlapped with NP signal (**G**) were determined for each day post infection. Visualization and quantification was performed in Imaris. Scale bars, 1mm.

### The initial round of viral replication triggers equivalent levels of type I and type III IFN signaling in the lung

A previous study indicated that type I and type III IFNs exhibit distinct induction kinetics following IAV infection, with the expression of type I IFNs occurring later than type III IFNs^15^. The same study also suggested that the amount of viral replication required to induce type I IFN expression is higher than that for type III IFN. These data suggested that type III IFN might be the primary IFN secreted in response to the earliest rounds of viral replication. To clarify the relative contributions of type I and type III IFNs to the innate immune response to the initial round of IAV infection, we used a recombinant PR8 virus in which the HA gene was replaced with mCherry, rendering the virus incapable of multi-round replication (scPR8)^27^. To determine the dose of scPR8 required to induce a detectable IFN response, we infected WT mice with a range of inoculum doses and measured viral genome load and *Ifit3* transcript levels in the lung at 1 dpi (**Fig 4A,B**). Viral genome copy numbers in the lung increased with input dose, as expected (**Fig 4A**). In contrast, we were only able to detect induction of *Ifit3* above background at the highest concentration of virus used (3x10^5^ NP expressing units, NPEU^28^) (**Fig 4B**). This may reflect a threshold of infected cell numbers that must be crossed to ensure an IFN response given the small percentage of IAV-infected cells that express IFN^29–32^.

We next evaluated the relative contributions of type I and type III IFN signaling to ISG induction following scPR8 infection by infecting WT, *Ifnar1^-/-^*, *Ifnlr1^-/-^*, and DKO mice with 3x10^5^ NPEU of scPR8 and measuring viral genome load and *Ifit3* transcript levels in the lung at 1 dpi. We observed no significant differences in levels of viral genomic RNA across the different mouse strains at 1 dpi (**Fig 4C**). However, we observed significant differences in induction of *Ifit3* transcript between WT, *Ifnar1^-/-^*, or *Ifnlr1^-/-^* mice compared to DKO mice but not between single knockouts or WT, suggesting that type I and type III IFN drive functionally redundant levels of ISG induction during the initial round of viral replication in the mouse lung (**Fig 4D**).

**Figure 4.**
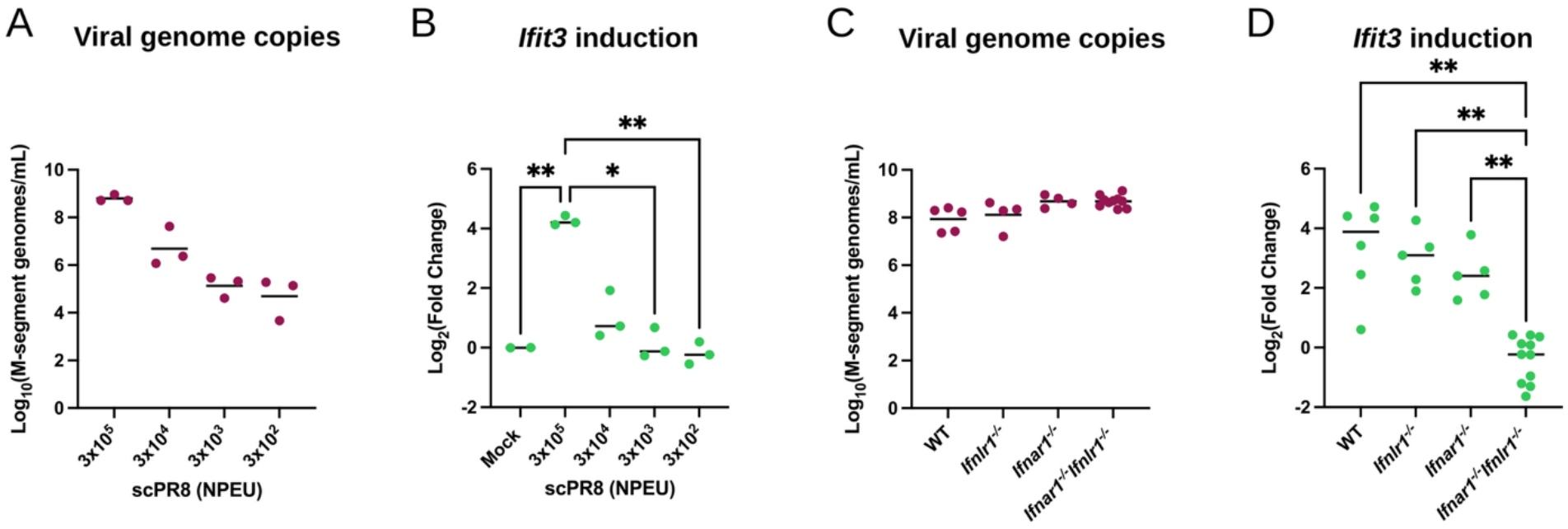
During the first round of PR8 infection, either type I or type III interferon signaling is sufficient for Ifit3 induction. We examined viral replication (**A**) and Ifit3 induction (**B**) across a range of doses of single-cycle PR8 (scPR8) one-day post infection to select a working dose for subsequent experiments. At the highest viral inoculum (3x10^5^ NPEU), we compared viral copy number (**C**) and Ifit3 induction (**D**) across genotypes. Genome copies did not differ between genotypes (**C**). Ifit3 induction was significantly reduced in DKO mice compared with WT, Ifnlr1^-/-^ and Ifnar1^-/-^ mice, whereas neither single knockout differed from WT (**D**). Ifit3 fold change is relative to genotype-matched mock-infected controls and log2-transformed. Genome copies are log10-transformed. Lines show the mean. Brown-Forsythe and Welch ANOVA statistical tests were performed, and only statistically significant comparisons are shown. *P<0.05, **P<0.01.

### Early viral spatial spread within the lungs is not restricted by the IFN response

One of the primary functions of the IFN system is to restrict viral spread by activating the antiviral defenses of neighboring cells before they become infected^33^. To determine whether type I and type III IFNs play distinct or redundant roles in restricting viral spatial spread within the lung, we infected WT, *Ifnar1^-/-^*, *Ifnlr1^-/-^*, and DKO mice with 200 TCID_50_ PR8 and used the 3D imaging approach described above to visualize and quantify the spatial patterns of viral replication and *Ifit3* expression at 3 dpi (**Fig 5**). We did not observe any significant differences in viral signal intensity or volume between the different IFN receptor knockout mice compared to WT mice (**Fig 5A-C**). These data suggest that neither type I nor type III IFN signaling play a significant role in controlling IAV spatial spread within the lung over the first 3 days of infection.

Consistent with previous results, we observed significant reduction of both signal volume and intensities of *Ifit3* in DKO mice compared to WT (**Fig 5D-F**). *Ifit3* signal volume and intensity in *Ifnar1^-/-^* and *Ifnlr1^-/-^* mice were both closer in intensity and magnitude to WT mice than DKO, again suggesting that either type I or type III IFN signaling can largely compensate for the loss of the other in driving ISG expression. These data indicate that both the spatial distribution and intensity of the ISG response were significantly reduced in the DKO mice, but that this reduction did not result in significant increases in the extent of spatial spread or gene expression by the virus.

**Figure 5.**
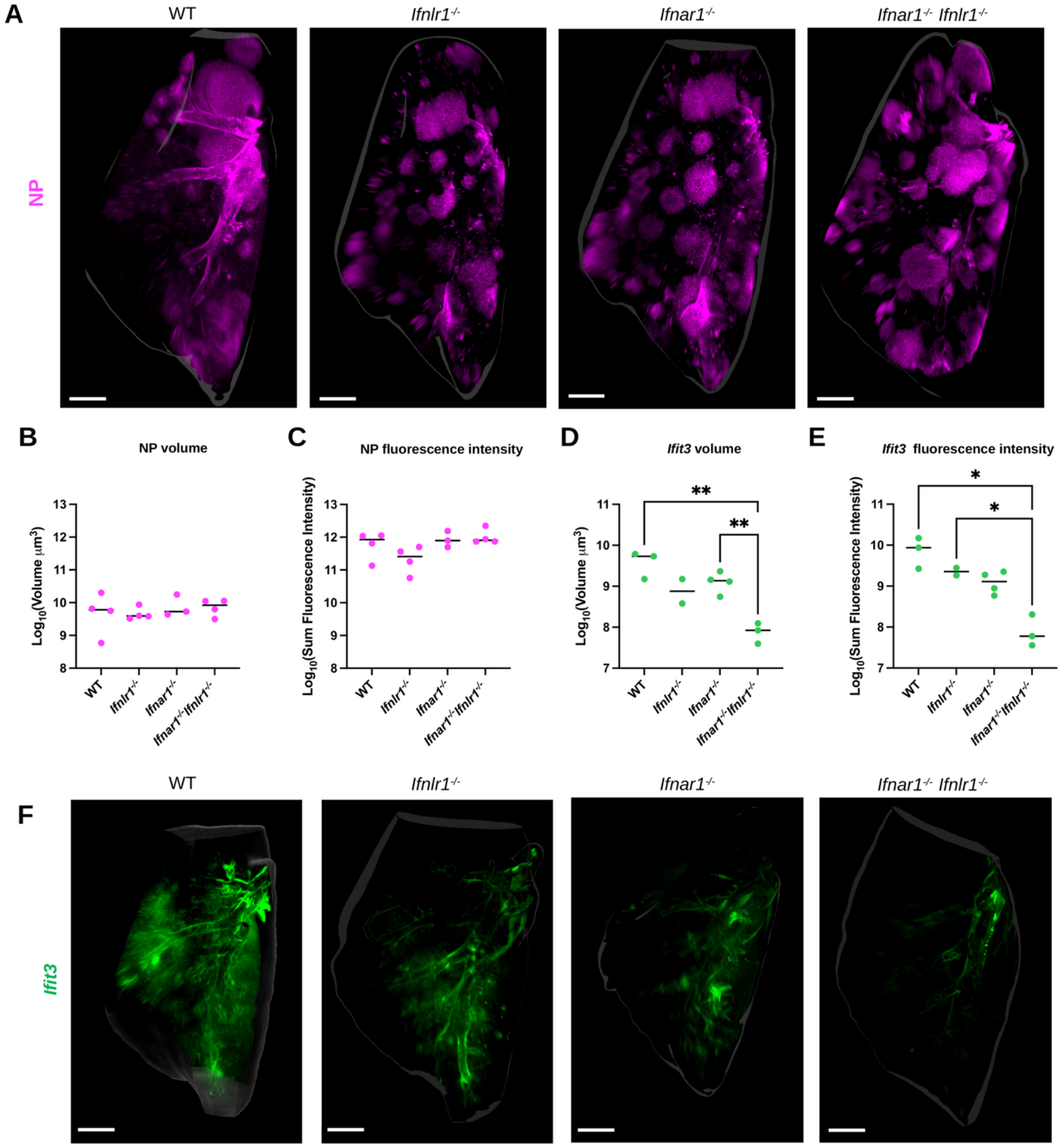
Whole-lobe imaging confirms reduced Ifit3 induction in interferon signaling-deficient mice, independent of viral spread. We performed whole-lobe imaging in WT (C57BL/6J), Ifnlr1^-/-^, Ifnar1^-/-^, and Ifnar1^-/-^ Ifnlr1^-/-^ mice using replicating PR8 at 3 days post-infection. Representative images show PR8 NP (**A**, magenta). Quantification of NP volumetric spread (**B**) and total NP signal intensity (**C**) showing no significant differences between genotypes. We separately quantified Ifit3 induction from lobes in an independent infection where volumetric spread **(D)** and total expression **(E)** of Ifit3 were both significantly reduced in Ifnar1^-/-^ Ifnlr1^-/-^ mice consistent with our qPCR findings (Fig 1) and single-cycle infection data (Fig 4). Representative Ifit3 images (**F**, green) corresponding to the quantification are shown for WT, Ifnlr1^-/-^, Ifnar1^-/-^ and Ifnar1^-/-^ Ifnlr1^-/-^ mice. Brown-Forsythe and Welch ANOVA statistical tests were performed, and only statistically significant comparisons are shown. *P<0.05, **P<0.01.

Mouse models are one of the most widely used and powerful tools for dissecting mechanisms of viral pathogenesis and immunity^34^. Despite the thousands of studies carried out in mice and other small animal systems to quantify viral and host dynamics, we still have a very poor understanding of how these dynamics are shaped by the complex 3D architecture of intact tissue systems. This is due to technical limitations that effectively limit most spatial analyses methods (*e.g.* tissue histology, spatial transcriptomics, two-photon microscopy, and confocal microscopy) to either 2 dimensions or very shallow depths^35,36^. To overcome these limitations, we developed an imaging workflow based on optical tissue clearing and light sheet fluorescence microscopy that facilitates the high-resolution visualization of viral and host gene expression throughout whole organ systems. This method has enormous potential for dissecting the 3D viral and immune dynamics of a wide array of infection systems.

We used this approach to examine the independent effects of type I and type III IFN signaling on restricting spatial spread of IAV in the mouse lung. Surprisingly, we found that type I and type III IFN signaling play largely redundant roles in driving the ISG response in this system. These findings support previous reports of redundancy between type I and III signaling in airway epithelia^37,38^. Studies reporting distinct roles for type I or type III differed from ours in some key ways that may explain the discordance in results^15,39^. Klinkhammer et al. observed a lung phenotype in *Ifnlr1*^-/-^ mice only when a 10 µl inoculum confined infection to the upper airways, and saw no difference in lung replication with standard 40 µl delivery^39^. Galani *et al*. described IFN-λ acting before type I IFN, and our earliest ISG measurements may miss that window^15^.

Additionally, Mordstein *et al*. used mice carrying functional *Mx1* alleles, which mount a more potent innate response to influenza than standard laboratory strains^38^. Altogether, these studies suggest that type I and type III IFNs may play distinct roles within the respiratory tract under some circumstances; however, it remains unclear how these differences in the mouse model relate to infection dynamics in humans.

Our observation that the spatial spread of IAV in the lung was indistinguishable between WT and DKO mice suggests the spatial structure of IAV infection is primarily shaped by physical and biochemical barriers to virion diffusion and innate immune factors other than IFN signaling, at least under the conditions tested. It is important to point out that these mice were naïve, and that in IAV-experienced individuals, tissue resident memory cells and antibodies likely contribute to restricting viral spread in ways that we do not capture here. The spatial structure of viral populations likely influences within-host evolutionary dynamics and transmission potential^5,7,10^, thus defining the specific factors that govern viral spatial spread represents an important question in fundamental virus biology.

Our imaging analyses revealed some unexpected aspects of the spatial dimensions of the IFN response within the lung that are worthy of future study. First, early ISG expression often extended into regions of the conducting airways that were quite distant from viral signal. These distances give an idea of how far soluble IFNs can diffuse within the respiratory tract, an important parameter for understanding the capacity of IFNs to restrict viral spread in complex tissues. Second, ISG expression was often distal to viral signal, suggesting that IFNs could either diffuse against the flow of mucociliary clearance, which moves unidirectionally towards the trachea and mouth^40,41^, or act effectively at the basolateral surface. These observations highlight the need to better understand the physical forces that influence IFN diffusion *in vivo*. Finally, the lack of spatial overlap (<30%) that we observed between NP and *Ifit3* expression within the lung was notable and likely reflects the mutually antagonistic effects of viral replication and IFN signaling^14,29,42^. We expect that the degree of overlap may vary between viruses depending on both the strength of their ability to suppress IFN signaling and their sensitivity to restriction by ISG expression.

Our observation that a high dose of scPR8 (3x10^5^ NPEU) was required to trigger a significant increase in *Ifit3* expression suggests that there is a threshold number of infected cells required to reliably trigger an IFN response. This is consistent with the observations made by our group and others that only a fraction of infected cells are capable of expressing IFN^29,30,32,43^. However, it seems unlikely that the fraction of IFN-licensed cells is as small as ∼1 in 10^5^ cells. We don’t know what percentage of the scPR8 inoculum successfully infected cells within the lung. It is also possible that the sensitivity of RT-qPCR-based methods for detecting the induction of gene expression within homogenized tissue may be poor. Regardless, future studies should endeavor to define the probability of IFN induction at the single cell level in different cell and tissue types *in vivo*. We used *Ifit3* as a surrogate for the broader ISG response and it would be interesting to examine spatial patterns of other ISGs to determine how generalizable these findings are.

Our study has several limitations. First, these data reflect the state of the system at distinct timepoints and thus we cannot rule out that areas where only ISG was detected might have previously also exhibited viral gene expression that was cleared prior to fixation. In addition, we identified tissue structures by morphology rather than with compartment-specific markers, so we cannot definitively assign NP or *Ifit3* signal to a particular tissue compartment or cell type. Also, this study only examined the lung. The interplay between virus and IFN signaling may differ significantly in other key respiratory tissue sites such as the nasal turbinates and trachea. Finally, as mentioned above, the mouse strains we used lack functional copies of Mx1. Our results might differ in an Mx1-competent context, however it is important to point out that other ISGs present in our system, such as IFITM3 and ISG15^44–47^, can potently restrict IAV replication.

In summary, we established a new experimental and analytical workflow to generate and quantify high-resolution 3D spatial information on viral and host gene expression within whole organs. We used this new window into virus-host interactions to reveal a surprising degree of spatial redundancy between type I and type III IFNs in early control of IAV replication in the mouse lung. These data, and future studies using similar approaches, will provide new perspectives on how infection dynamics are shaped and influenced by innate immune factors and the complex 3D architecture of vertebrate organ systems.

## MATERIALS AND METHODS

### Mice

C57BL/6J female mice were purchased from The Jackson Laboratory. *Ifnar1^-/-^*, *Ifnlr1^-/-^*, *Ifnar1^-/-^ Ifnlr1^-/-^* (DKO) mice were a generous gift from Helen Lazear (University of North Carolina Chapel Hill) and maintained at the University of Illinois Urbana-Champaign. All mouse experiments were carried out in accordance with an animal study protocol approved by the University of Illinois Institutional Animal Care and Use Committee.

### Viruses and Cells

Recombinant A/Puerto Rico/8/1934 (PR8) was recovered through standard 8-plasmid reverse genetics system using the pDZ vector^48^. To generate single-cycle PR8 (scPR8), we replaced the WT HA plasmid with a plasmid that encodes the untranslated regions and terminal coding sequences of the HA segment but replaces the majority of the HA coding sequence with mCherry (pDZ HA:mCherry)^27^. This construct was a generous gift of Dr. Ryan Langlois (University of Minnesota Twin Cities). The pDZ HA:mCherry plasmid, the remaining segment PR8 pDZ plasmids, and a lentiviral plasmid expressing HA protein (pCI) in trans were transfected in 293T cells to propagate scPR8 seed stock collected at 24 hpi. Working viral stocks were generated by infecting the MDCK:HA cells and harvesting at 72 hpi. Supernatant was clarified at 3,000 rpm for 10 min and stored until use at -70°C. MDCK cells with a stably integrated HA gene (MDCK:HA) were grown in MEM plus GlutaMAX (Gibco), 8.3% fetal bovine serum (FBS), at 37°C and 5% CO_2_.

Quantification of PR8 stocks was done by standard TCID50 assay using MDCK-SIAT cells and scPR8 stocks were quantified by infecting A549s with serial dilutions of virus and quantifying the number of NP-expressing cells by flow cytometry to calculate NP-expressing units (NPEU), as described previously^28^.

### Mouse infection, lung clearing, and staining

Mice were intranasally infected with 200 TCID₅₀ PR8 or different doses (measured in NPEU) of scPR8 of virus diluted in PBS+/+ with 0.1% bovine serum albumin (Sigma) or buffer alone upon isoflurane anesthetization and euthanized at the indicated timepoints for tissue collection. For whole lobe imaging, lungs were then perfused with 5 mL 4% paraformaldehyde (EMS) in PBS and 0.1% BSA through the right ventricle. Before removing the lungs, they were inflated through the trachea with approximately 2 mL (or until completely inflated) 4% paraformaldehyde with an 18G needle. Before removal, the trachea was tied off with surgical twine to keep the lungs inflated and kept in 4% PFA overnight rocking at 4°C.

The large left lobe was used for all analyses and was removed from the remainder of the lung and washed three times with PBS for 30 minutes each while rocking at room temperature. Methanol (MeOH) dehydration was performed stepwise at 25%, 50%, 75%, and 100% concentrations at the benchtop for at least one hour each step. Bleaching the lobe was performed overnight in 3% H_2_O_2_ diluted in MeOH at 4°C. Samples were rehydrated with the above concentrations in reverse for one hour each step, followed by washing the lobes in PBS twice for 30 mins.

Hybridization Chain Reaction (HCR) staining was performed directly after bleaching by first equilibrating the tissue in pre-warmed (37°C) hybridization buffer (Molecular Instruments) for one hour at 37°C. Fresh hybridization buffer was pre-mixed with the 10 uL of each probe (3 pmol/uL, 20 probe set targets from Molecular Instruments) in a total of 500 uL buffer per lobe. The probe was allowed to diffuse through the sample for two to three days rocking at 37°C. Excess probe was removed with the sequential washes of pre-warmed wash buffer for one hour rocking at 37°C and two additional washes of 5x Saline-Sodium Citrate with Tween-20 (SSCT) for an hour. Room temperature amplification buffer equilibrated the tissue while 10uL of each hairpin was heated for 90 seconds at 95°C and allowed to slowly return to room temperature. Hairpin amplifiers in amplification buffer were incubated with tissue rocking at room temperature for three days in the dark. Excess amplifier was removed with four one hour washes in PBST.

Immunolabeling was performed after transcript staining. Our protocol was adapted from the iDISCO protocol^25^ and general solutions can be found on the iDISCO website (https://idisco.info/). Tissue was permeabilized for 48 hours and then blocked with serum for 48 hours at 37°C. Tissue was stained with polyclonal rabbit anti-NP (ThermoScientific) at a dilution of 1:500, in 1 mL on a rocker shaker at 37°C for 72 hours. This was followed with secondary antibody staining, anti-rabbit conjugated with AlexaFlour 568 or 790 (ThermoScientific) at a dilution of 1:1000, for 72 hours at 37°C. Unbound antibodies were washed with buffer five times for at least an hour each. Dehydration in MeOH was performed, and tissue was cleared with 1:3 ratio of dichloromethane (DCM) to MeOH shaking for three hours. Residual methanol was removed with two washes of 100% DCM for 15 minutes shaking, each. Lungs were transferred to a full scintillation vial with dibenzyl ether (DBE) and equilibrated for at least 24 hours prior to imaging.

Light sheet fluorescent microscopy (LSFM) was performed with an UltraMicroscope II (Miltenyi Biotec). Tissue autofluorescence was captured with the 488 nm laser, NP was captured in 561 nm or 785 nm laser and Ifit3 transcript was captured with the 647 nm laser. Tissue was imaged up to a depth of 3 mm with a 2 μm step-size.

### Imaging analysis

LSFM files were uploaded and converted into a 3D image in Imaris (Bitplane USA, version x64 9.9.1). The Surfaces tool was used to create volumetric masks by manually applying a threshold to mask fluorescence of each channel, making sure to check the object-object statistics in the initial menu to compute spatial and quantitative metrics. Thresholding was validated visually where extraneous markings due to surface staining or bubbles were removed from the analysis. To account for background and basal signal, uninfected lobes from each genotype were stained, cleared and imaged alongside infected lobes (n = 2-3 per genotype, per experiment). To measure the fluorescence intensity, the spots tool was used to segment the fluorescence into 10 μm spheres for each channel. The sum of the fluorescence intensity of all spots within each channel were added to capture the total fluorescence intensity for the channels in each lung. The surface overlap was extracted in the object-object statistics drop down for each surface created. For each channel and metric (volume and summed fluorescence intensity), we subtracted the mean value of the genotype-matched mock infected lobes from each infected lobe of the same genotype. Background-subtracted values were then log10-transformed for statistical analysis.

### Quantification of viral and Host mRNA

Infected mouse lung RNA was collected using RNAeasy kits (Qiagen) after tissue homogenization in MACS M-tubes (Miltenyi Biotec). Host cDNA was synthesized using Verso cDNA synthesis kit (Thermo Fisher). The reactions consisted of 4 μL of 5x cDNA synthesis buffer, 2 μL of dNTPs, 1 μL Oligo-dT, 1 μL of RT enhancer, 1 μL of Verso enzyme, 5 μL of RNA and 6 μL of nuclease-free water. This mixture was incubated at 45°C for 50 min and 95°C for 2 min and held at 4°C and subsequently stored at -20°C to be used for quantitative PCR. TaqMan fast advanced master mix (Applied Biosystems) was used to carry out the qPCR in a QuantStudio 3 (Applied Biosystems). Reactions consisted of 10 μL of TaqMan fast advanced MM, 1 μL of target-specific primer/probe-set, 1 μL of cDNA and 7 μL of nuclease-free water. Specific primer/probe-sets used included *Ifit3* (Applied Biosystems: Mm01704846_s1), *Ifnl3* probe (Applied Biosystems: Mm00663660_g1), *Ifnb1* (Applied Biosystems: Mm00439552_s1), *Mx1* probe (Applied Biosystems: Mm00487796_m1), *Isg15* (Applied Biosystems: Mm01705338_s1), and *ActB* probe (Applied Biosystems: Mm2619580_g1). Cycle conditions for qPCR were setup as 50°C for 2 min, 95°C for 2 mins, and 40 cycles of 95°C for 1 second followed by 60°C for 20 seconds.

Virus quantification by RT-qPCR was measured using the same RNA samples used to measure host transcription. Viral M segment RNA was quantified using PowerUp SYBR Green Master Mix (Applied Biosystems) using M-segment specific primers from the WHO^49^. Cycle conditions for qPCR were setup as 50°C for 2 min, 95°C for 10 mins, and 40 cycles of 95°C for 15 seconds followed by 60°C for 1 minute.

### Statistical analysis

Statistical analyses were performed in GraphPad Prism. Fold-change values from RT-qPCR (2^-ΔΔCt, relative to ActB and genotype-matched mock-infected controls) were log_2_-transformed prior to analysis. Viral titers (TCID_50_/mL), M-segment genome copies/mL, and imaging measurements, segmented volume and summed fluorescence intensity, were log_10_-transformed. For imaging data, the mean of the genotype-matched mock-infected lobes from the same experiment was subtracted from each infected lobe before log transformation. For comparisons among genotypes at a single timepoint or dose (Figs 4 and 5), we used Brown-Forsythe and Welch ANOVA, followed by Dunnett’s T3 multiple-comparisons test. For the time-course experiments (Fig 1), we used two-way ANOVA, followed by Tukey’s multiple-comparisons test within each day. Fig 3 is descriptive and was not subjected to statistical testing. All tests were two-sided, and P < 0.05 was considered significant. Data are shown as individual mice with the mean.

## ACKNOWLEDGEMENTS

We are grateful for the assistance of Glenn Fried and Kingsley Boateng within the Carl R. Woese Institute for Genomic Biology for their assistance with microscopy. Funding was provided in part through NIH R01AI179910 and U01AI186993.

## Notes

### Competing Interest Statement

The authors have declared no competing interest.

## REFERENCES

1. Tran, V., Moser, L.A., Poole, D.S., and Mehle, A. (2013). Highly Sensitive Real-Time In Vivo Imaging of an Influenza Reporter Virus Reveals Dynamics of Replication and Spread. Journal of Virology 87, 13321–13329. 10.1128/JVI.02381-13.

2. Heaton, N.S., Leyva-Grado, V.H., Tan, G.S., Eggink, D., Hai, R., and Palese, P. (2013). In Vivo Bioluminescent Imaging of Influenza A Virus Infection and Characterization of Novel Cross-Protective Monoclonal Antibodies. Journal of Virology 87, 8272–8281. 10.1128/jvi.00969-13.

3. Pan, W., Dong, Z., Li, F., Meng, W., Feng, L., Niu, X., Li, C., Luo, Q., Li, Z., Sun, C., et al. (2013). Visualizing influenza virus infection in living mice. Nat Commun 4, 2369. 10.1038/ncomms3369.

4. Matrosovich, M.N., Matrosovich, T.Y., Gray, T., Roberts, N.A., and Klenk, H.-D. (2004). Human and avian influenza viruses target different cell types in cultures of human airway epithelium. Proc Natl Acad Sci U S A 101, 4620–4624. 10.1073/pnas.0308001101.

5. Amato, K.A., Haddock, L.A., Braun, K.M., Meliopoulos, V., Livingston, B., Honce, R., Schaack, G.A., Boehm, E., Higgins, C.A., Barry, G.L., et al. (2022). Influenza A virus undergoes compartmentalized replication in vivo dominated by stochastic bottlenecks. Nat Commun 13, 3416. 10.1038/s41467-022-31147-0.

6. Sims, A., Tornaletti, L.B., Jasim, S., Pirillo, C., Devlin, R., Hirst, J.C., Loney, C., Wojtus, J., Sloan, E., Thorley, L., et al. (2023). Superinfection exclusion creates spatially distinct influenza virus populations. PLoS Biol 21, e3001941. 10.1371/journal.pbio.3001941.

7. Gallagher, M.E., Brooke, C.B., Ke, R., and Koelle, K. (2018). Causes and Consequences of Spatial Within-Host Viral Spread. Viruses 10, 627. 10.3390/v10110627.

8. Sanjuán, R. (2018). Collective properties of viral infectivity. Current Opinion in Virology 33, 1–6. 10.1016/j.coviro.2018.06.001.

9. Ganti, K., Bagga, A., Carnaccini, S., Ferreri, L.M., Geiger, G., Joaquin Caceres, C., Seibert, B., Li, Y., Wang, L., Kwon, T., et al. (2022). Influenza A virus reassortment in mammals gives rise to genetically distinct within-host subpopulations. Nat Commun 13, 6846. 10.1038/s41467-022-34611-z.

10. Ferreri, L.M., Seibert, B., Caceres, C.J., Patatanian, K., Holmes, K.E., Gay, L.C., Cargnin Faccin, F., Cardenas, M., Carnaccini, S., Shetty, N., et al. (2025). Dispersal of influenza virus populations within the respiratory tract shapes their evolutionary potential. Proceedings of the National Academy of Sciences 122, e2419985122. 10.1073/pnas.2419985122.

11. Sun, J., and Brooke, C.B. (2018). Influenza A Virus Superinfection Potential Is Regulated by Viral Genomic Heterogeneity. mBio 9. 10.1128/mBio.01761-18.

12. Lazear, H.M., Schoggins, J.W., and Diamond, M.S. (2019). Shared and Distinct Functions of Type I and Type III Interferons. Immunity 50, 907–923. 10.1016/j.immuni.2019.03.025.

13. Mostafavi, S., Yoshida, H., Moodley, D., LeBoité, H., Rothamel, K., Raj, T., Ye, C.J., Chevrier, N., Zhang, S.-Y., Feng, T., et al. (2016). Parsing the Interferon Transcriptional Network and Its Disease Associations. Cell 164, 564–578. 10.1016/j.cell.2015.12.032.

14. Schoggins, J.W. (2019). Interferon-Stimulated Genes: What Do They All Do? Annu. Rev. Virol. 6, 567–584. 10.1146/annurev-virology-092818-015756.

15. Galani, I.E., Triantafyllia, V., Eleminiadou, E.-E., Koltsida, O., Stavropoulos, A., Manioudaki, M., Thanos, D., Doyle, S.E., Kotenko, S.V., Thanopoulou, K., et al. (2017). Interferon-λ Mediates Non-redundant Front-Line Antiviral Protection against Influenza Virus Infection without Compromising Host Fitness. Immunity 46, 875–890.e6. 10.1016/j.immuni.2017.04.025.

16. Ladinsky, M.S., Khamaikawin, W., Jung, Y., Lin, S., Lam, J., An, D.S., Bjorkman, P.J., and Kieffer, C. (2019). Mechanisms of virus dissemination in bone marrow of HIV-1–infected humanized BLT mice. eLife 8, e46916. 10.7554/eLife.46916.

17. Zhang, T., Gupta, A., Frederick, D., Layman, L., Smith, D.M., Gianella, S., and Kieffer, C. (2021). 3D Visualization of Immune Cell Populations in HIV-Infected Tissues via Clearing, Immunostaining, Confocal, and Light Sheet Fluorescence Microscopy. J Vis Exp, 10.3791/62441. https://doi.org/10.3791/62441.

18. De Vos, W.H., Beghuin, D., Schwarz, C.J., Jones, D.B., van Loon, J.J.W.A., Bereiter-Hahn, J., and Stelzer, E.H.K. (2014). Invited Review Article: Advanced light microscopy for biological space research. Rev. Sci. Instrum. 85, 101101. 10.1063/1.4898123.

19. Choi, H.M.T., Schwarzkopf, M., Fornace, M.E., Acharya, A., Artavanis, G., Stegmaier, J., Cunha, A., and Pierce, N.A. (2018). Third-generation *in situ* hybridization chain reaction: multiplexed, quantitative, sensitive, versatile, robust. Development 145, dev165753. 10.1242/dev.165753.

20. Ueda, H.R., Ertürk, A., Chung, K., Gradinaru, V., Chédotal, A., Tomancak, P., and Keller, P.J. (2020). Tissue clearing and its applications in neuroscience. Nat Rev Neurosci 21, 61–79. 10.1038/s41583-019-0250-1.

21. Richardson, D.S., Guan, W., Matsumoto, K., Pan, C., Chung, K., Ertürk, A., Ueda, H.R., and Lichtman, J.W. (2021). TISSUE CLEARING. Nat Rev Methods Primers 1, 84. 10.1038/s43586-021-00080-9.

22. Major, J., Crotta, S., Llorian, M., McCabe, T.M., Gad, H.H., Priestnall, S.L., Hartmann, R., and Wack, A. (2020). Type I and III interferons disrupt lung epithelial repair during recovery from viral infection. Science 369, 712–717. 10.1126/science.abc2061.

23. Kramer, E.E., Steadman, P.E., Epp, J.R., Frankland, P.W., and Josselyn, S.A. (2018). Assessing Individual Neuronal Activity Across the Intact Brain: Using Hybridization Chain Reaction (HCR) to Detect Arc mRNA Localized to the Nucleus in Volumes of Cleared Brain Tissue. Current Protocols in Neuroscience 84, e49. 10.1002/cpns.49.

24. Pisano, T.J., Hoag, A.T., Dhanerawala, Z.M., Guariglia, S.R., Jung, C., Boele, H.-J., Seagraves, K.M., Verpeut, J.L., and Wang, S.S.-H. (2022). Automated high-throughput mouse transsynaptic viral tracing using iDISCO+ tissue clearing, light-sheet microscopy, and BrainPipe. STAR Protocols 3, 101289. 10.1016/j.xpro.2022.101289.

25. Renier, N., Wu, Z., Simon, D.J., Yang, J., Ariel, P., and Tessier-Lavigne, M. (2014). iDISCO: a simple, rapid method to immunolabel large tissue samples for volume imaging. Cell 159, 896–910. 10.1016/j.cell.2014.10.010.

26. Moltedo, B., López, C.B., Pazos, M., Becker, M.I., Hermesh, T., and Moran, T.M. (2009). Cutting edge: stealth influenza virus replication precedes the initiation of adaptive immunity. J Immunol 183, 3569–3573. 10.4049/jimmunol.0900091.

27. Sjaastad, L.E., Fay, E.J., Fiege, J.K., Macchietto, M.G., Stone, I.A., Markman, M.W., Shen, S., and Langlois, R.A. (2018). Distinct antiviral signatures revealed by the magnitude and round of influenza virus replication in vivo. PNAS 115, 9610–9615. 10.1073/pnas.1807516115.

28. Brooke, C.B., Ince, W.L., Wei, J., Bennink, J.R., and Yewdell, J.W. (2014). Influenza A virus nucleoprotein selectively decreases neuraminidase gene-segment packaging while enhancing viral fitness and transmissibility. Proc. Natl. Acad. Sci. U.S.A. 111, 16854–16859. 10.1073/pnas.1415396111.

29. Rivera-Cardona, J., Kakuturu, N., Rowland, E.F., Teo, Q.W., Thayer, E.A., Tan, T.J.C., Sun, J., Kieffer, C., Wu, N.C., and Brooke, C.B. (2024). Seasonal influenza a virus lineages exhibit divergent abilities to antagonize interferon induction and signaling. PLoS Pathog 20, e1012727. 10.1371/journal.ppat.1012727.

30. Sun, J., Vera, J.C., Drnevich, J., Lin, Y.T., Ke, R., and Brooke, C.B. (2020). Single cell heterogeneity in influenza A virus gene expression shapes the innate antiviral response to infection. PLoS Pathog 16, e1008671. 10.1371/journal.ppat.1008671.

31. Russell, A.B., Trapnell, C., and Bloom, J.D. (2018). Extreme heterogeneity of influenza virus infection in single cells. eLife 7. 10.7554/eLife.32303.

32. Rivera-Cardona, J., Mahajan, T., Thayer, E.A., Kakuturu, N.R., Teo, Q.W., Lederer, J., Rowland, E.F., Heimburger, K., Sun, J., McDonald, C.A., et al. (2026). Intrinsic OASL expression governs heterogeneity in interferon induction during influenza A virus infection. Proc. Natl. Acad. Sci. U.S.A. 123, e2509560123. 10.1073/pnas.2509560123.

33. Hoffmann, H.-H., Schneider, W.M., and Rice, C.M. (2015). Interferons and viruses: an evolutionary arms race of molecular interactions. Trends in Immunology 36, 124–138. 10.1016/j.it.2015.01.004.

34. Sarkar, S., and Heise, M.T. (2019). Mouse Models as Resources for Studying Infectious Diseases. Clin Ther 41, 1912–1922. 10.1016/j.clinthera.2019.08.010.

35. Holdener, C., Jiang, S., Sutherland, D.M., Griswold, K.A., Dermody, T.S., Parker, J.S.L., and De Vlaminck, I. (2025). Spatial Transcriptomics to Study Virus-Host Interactions. Annual Review of Virology 12, 379–399. 10.1146/annurev-virology-092623-104926.

36. Vrba, S.M., and Hickman, H.D. (2022). Imaging viral infection in vivo to gain unique perspectives on cellular antiviral immunity. Immunol Rev 306, 200–217. 10.1111/imr.13037.

37. Crotta, S., Davidson, S., Mahlakoiv, T., Desmet, C.J., Buckwalter, M.R., Albert, M.L., Staeheli, P., and Wack, A. (2013). Type I and Type III Interferons Drive Redundant Amplification Loops to Induce a Transcriptional Signature in Influenza-Infected Airway Epithelia. PLOS Pathogens 9, e1003773. 10.1371/journal.ppat.1003773.

38. Mordstein, M., Kochs, G., Dumoutier, L., Renauld, J.-C., Paludan, S.R., Klucher, K., and Staeheli, P. (2008). Interferon-λ Contributes to Innate Immunity of Mice against Influenza A Virus but Not against Hepatotropic Viruses. PLOS Pathogens 4, e1000151. 10.1371/journal.ppat.1000151.

39. Klinkhammer, J., Schnepf, D., Ye, L., Schwaderlapp, M., Gad, H.H., Hartmann, R., Garcin, D., Mahlakõiv, T., and Staeheli, P. IFN-λ prevents influenza virus spread from the upper airways to the lungs and limits virus transmission. eLife 7, e33354. 10.7554/eLife.33354.

40. Randell, S.H., and Boucher, R.C. (2006). Effective Mucus Clearance Is Essential for Respiratory Health. American Journal of Respiratory Cell and Molecular Biology 35, 20–28. 10.1165/rcmb.2006-0082SF.

41. Bustamante-Marin, X.M., and Ostrowski, L.E. (2017). Cilia and Mucociliary Clearance. Cold Spring Harb Perspect Biol 9, a028241. 10.1101/cshperspect.a028241.

42. García-Sastre, A. (2017). Ten Strategies of Interferon Evasion by Viruses. Cell Host & Microbe 22, 176–184. 10.1016/j.chom.2017.07.012.

43. Russell, A.B., Elshina, E., Kowalsky, J.R., Te Velthuis, A.J.W., and Bloom, J.D. (2019). Single-cell virus sequencing of influenza infections that trigger innate immunity. J. Virol. 10.1128/JVI.00500-19.

44. Brass, A.L., Huang, I.-C., Benita, Y., John, S.P., Krishnan, M.N., Feeley, E.M., Ryan, B.J., Weyer, J.L., van der Weyden, L., Fikrig, E., et al. (2009). The IFITM Proteins Mediate Cellular Resistance to Influenza A H1N1 Virus, West Nile Virus, and Dengue Virus. Cell 139, 1243–1254. 10.1016/j.cell.2009.12.017.

45. Everitt, A.R., Clare, S., Pertel, T., John, S.P., Wash, R.S., Smith, S.E., Chin, C.R., Feeley, E.M., Sims, J.S., Adams, D.J., et al. (2012). IFITM3 restricts the morbidity and mortality associated with influenza. Nature 484, 519–523. 10.1038/nature10921.

46. Lenschow, D.J., Lai, C., Frias-Staheli, N., Giannakopoulos, N.V., Lutz, A., Wolff, T., Osiak, A., Levine, B., Schmidt, R.E., García-Sastre, A., et al. (2007). IFN-stimulated gene 15 functions as a critical antiviral molecule against influenza, herpes, and Sindbis viruses. Proc. Natl. Acad. Sci. U.S.A. 104, 1371–1376. 10.1073/pnas.0607038104.

47. Barkhymer, A.J., Becker, J.T., Shepherd, F.K., Mickelson, C.K., Pross, L.M., Salnikov, M., and Langlois, R.A. (2026). A chicken interferon stimulated gene screen reveals limited genes restricting influenza replication. Preprint at Microbiology, 10.64898/2026.07.24.740132 https://doi.org/10.64898/2026.07.24.740132.

48. Martínez-Sobrido, L., and García-Sastre, A. (2010). Generation of recombinant influenza virus from plasmid DNA. J Vis Exp, 2057. 10.3791/2057.

49. WHO information for the molecular detection of influenza viruses (2024).

